# EPPT: Combining foundation models with database knowledge to predict the cellular effect of chemical perturbations

**DOI:** 10.64898/2026.12.11.773245

**Authors:** Rufus H. Daw, Magnus Rattray

## Abstract

Accurate prediction of the cellular response to chemical perturbation is an open problem. Methods, ranging from task-specific methods to fine-tuned single cell foundation models (FMs), have seen increasing success but continue to inaccurately infer gene expression following perturbation. Biological priors can improve perturbation response prediction, yet their integration with single cell FMs remains underexplored. The Exposome, the sum of environmental exposures an individual experiences over their life-course, poses a complex prediction challenge as it encapsulates multifactorial, dose varying, and temporarily sensitive chemical perturbations. Despite this, cellular chemical exposure lends itself towards perturbation modelling techniques. Here we introduce Exposome Perturbation Post-Trainer (EPPT), a cell type and perturbation-aware model-fusion trainable framework designed to predict gene expression level changes in single cells. Our results show that EPPT delivers state-of-the-art unseen-drug perturbation prediction across distinct cellular contexts, surpassing machine learning baselines as well as established and current state-of-the-art chemical perturbation prediction methods. EPPT’s attribution analysis provides a proof of concept for examining how grouped perturbation information contributes to predicted gene expression responses. Together, EPPT provides a computational foundation for future single cell studies of the chemical exposome, with the potential to identify exposure-associated genes and cellular responses for experimental investigation.

## 1. Introduction

Recent advancements in perturbation technologies, such as genetic knockout or small molecule exposure, offer targeted methods of generating gene level representations of cellular perturbations [1-4]. Datasets generated via these methods, often at the transcriptomic level [5], have accelerated the development of computational models that capture combined representations of perturbation effect, the cellular state, and their relationship at bulk [6], and single cell resolutions [7]. Accurately capturing the mechanisms by which perturbations imprint upon gene functions and regulatory networks provides mechanistic insight into general cellular function, in addition to the cell’s perturbation response [5]. Such information is particularly useful in the context of drug discovery, where prediction of off-target effects and cellular toxicity can streamline therapeutic development [8, 9].

Cellular perturbation modelling also offers a promising approach to studying the Exposome [10]. The Exposome is defined as the sum of environmental exposures an individual experiences over their life-course [11, 12], and is comprised of various factors, including those that are physical, biological, and chemical [13]. We see cellular perturbation modelling as a useful approach to understanding the effects that chemical exposures can have on gene expression, gene regulatory networks, and generalised biological and/or inflammatory responses within human cells and tissues [14-17]. However, the characterisation of chemical exposure perturbation poses a particularly complex problem. Within the exposome, contextual factors and potential confounders complicate the interpretation of individual perturbation effects. Specifically, most real-life exposures occur concurrently, with differential temporal ordering, at varying doses [11]. Additionally, the constituent parts of even well-known exposures (wood smoke, phthalates, volatile organic compounds) are not yet fully characterised [18]. Despite this, better understanding of the mechanisms by which chemical exposures drive cell toxicity, inflammation, and pathology is needed, arguably addressable via perturbation modelling.

Deep learning methods for perturbation prediction have taken on multiple technical forms over time. Assuming an ‘encode’ – perturbation shift – ‘decode’ paradigm, initial task specific models applied latent representations of a given perturbation to control cell embeddings, be it the learned difference in embeddings between treatment and control groups [19], or the application of jointly learned perturbation embeddings to control embeddings [7]. Later methods, such as GEARS, incorporated knowledge graphs to inform gene level perturbation embeddings and predict transcriptome-wide expression changes [20], whilst methods such as chemCPA sought to predict cell level gene expression responses by integrating drug molecular structure [21]. More recently, task specific models have improved by moving toward distributional generative approaches [22, 23]. For example, scBalFlow uses conditional flow matching to predict cellular chemical perturbation effects [24]. By decoupling response strength estimation from the flow matching process, scBalFlow prevents weak or null signals in perturbation screens from obscuring strong transcriptional shifts, resulting in improved prediction performance.

With the advent of transformer architectures [25], and sufficient single cell sequencing data to supply them [26], foundation models (FMs) such as scGPT, Geneformer and scFoundation demonstrated promise in perturbation prediction [27-29]. Notably, these models were not built to exclusively perform perturbation prediction but could be adapted when paired with task specific fine-tuning and/or prediction components. Despite these developments many existing FMs and task-specific models fail to outperform simple linear models [30]. Although this may be partly attributed to the type of metric used to calculate model efficacy, rather than all recent models being poor predictors [31], the performance of current models still leaves much scope for improvement. Amelioration of poor FM performance and advancement in perturbation prediction cannot simply be achieved through adding more data, since transformer-based single cell FMs, unlike their language and vision model counterparts [32], do not consistently improve with scale [26].

Prediction accuracy can be improved via the inclusion of biological (particularly interactome-associated) priors, FM fine-tuning, and/or model fusion. Models such as GenBio’s STRING GNN – kNN pipeline and GEARS establish the value that biologically motivated priors can bring [20, 33]. Moreover, GenBio’s ‘Full Fusion’ model further demonstrates that combining heterogeneous pretrained FM representations across modalities can improve prediction over unimodal representations. Recent work by Bai et al., (2026) shows that frozen FM embeddings accompanied by attention restricting biological priors (Gene-Ontology, GNN-embedded perturbation conditions) exceed both linear model baselines and GEARS-based methods at predicting gene level perturbations. Indeed, PertAdapt and GenBio’s work suggest that the creation of frameworks that provide contextual biological priors to pre-existing FMs is a viable mechanism to improve cellular perturbation prediction [33, 34].

The integration of multiple FM representations with biological priors remains underexplored in chemical perturbation response prediction. We hypothesise that combining these sources of information can improve prediction by providing richer biological context. To test this hypothesis, we have developed Exposome Perturbation Post-Trainer (EPPT), a trainable, cell type- and perturbation-aware model-fusion framework that predicts gene expression level changes for individual cells.

## 2. Results

### 2.1 EPPT framework architecture

EPPT integrates frozen FM embeddings to provide single cell queries and contextual gene representations (**Figure 1A**). Because the fusion architecture operates on precomputed embeddings, this allows for alternative FMs to be used. Here we use scGPT to generate cell level embeddings from single cell RNA sequencing data, while BulkFormer provides contextual gene level embeddings from bulk RNA sequencing data [27, 35]. Interactome priors are incorporated through frozen gene embeddings generated by GNNs trained on protein association networks from STRING DB, and transcription factor-gene relationships from TRRUST v2, using a pipeline adapted from GenBio’s STRING GNN codebase [33, 36, 37]. Each gene embedding in the union of GNN gene sets is concatenated with its corresponding BulkFormer embedding. These concatenated embeddings are then projected to generate attention keys and values (see **Methods**). Batched single cell embeddings supply the query, where a user-specified metadata label associates each cell with its matching interactome/bulk RNA sequencing context. In EPPT’s current configuration this label is the cell type or cell line. Coarser cell type labels can also be used, provided that corresponding contextual embeddings are supplied.

**Figure 1.**
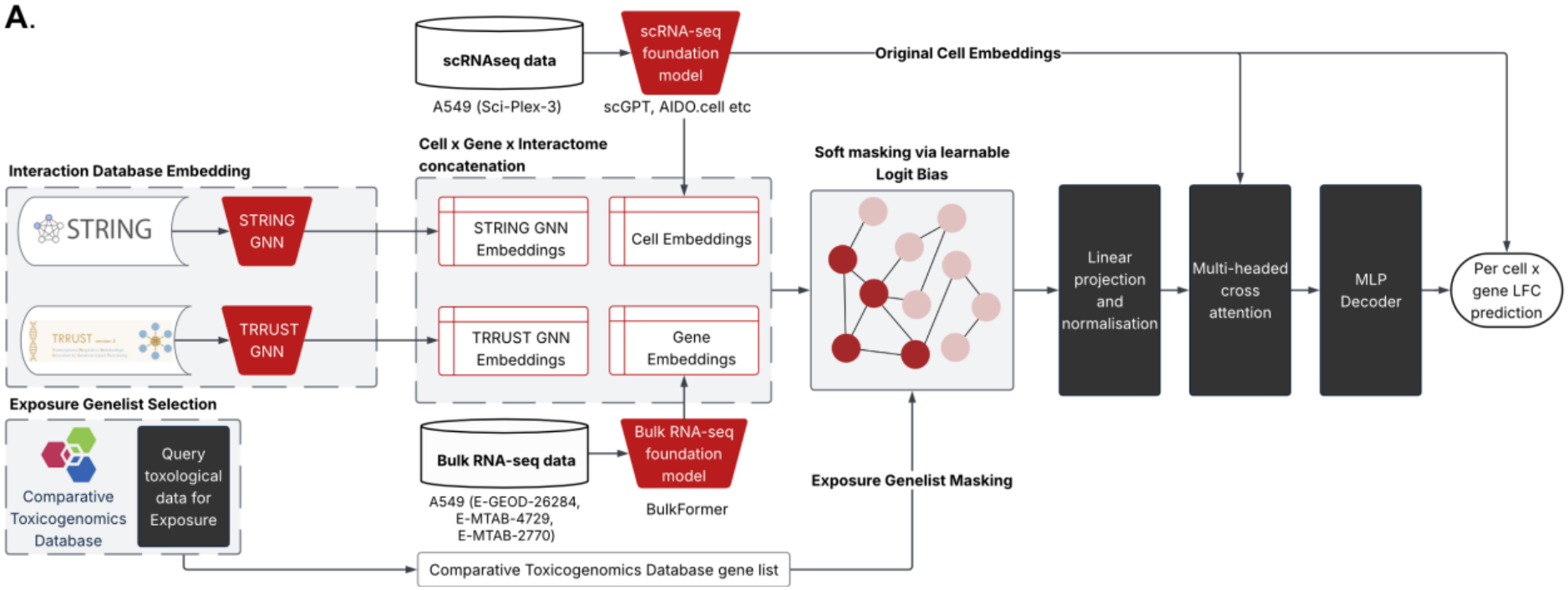
The EPPT framework. (**A**) Simplified sequence diagram of the EPPT framework architecture. A series of biological priors in the form of frozen GNN embeddings derived from the STRING and TRRUST v2 databases are concatenated with bulk RNA sequencing foundation model embeddings. Concatenated embeddings are soft masked by Comparative Toxicogenomic Database gene lists specific to a particular perturbation. Cell type label aware batched single cells (in this example A549 cells) are then passed as queries, and the biological priors as keys and values, to a multi-headed cross-attention module. Control and original cell embedding aware per cell x gene log2 fold change predictions are then generated for the specific perturbation to be predicted.

A known challenge in perturbation-response prediction is accounting for the imbalance between perturbation sensitive and insensitive genes [34]. To incorporate prior knowledge of perturbation–gene associations, EPPT uses chemical specific gene lists derived from literature curated interactions in the Comparative Toxicogenomics Database (CTD). Gene list membership determines the additive bias applied to each gene’s attention logit prior to softmax. The biases account for gene list size and include a shared learnable parameter (learned *α*) that adjusts the relative attention to listed and unlisted genes. Together, this provides a soft perturbation prior over attention weights for the concatenated biological embeddings, while still allowing genes outside of the CTD lists to contribute to model prediction.

The attention output generated is a cell- and perturbation-conditioned context vector, combining gene representations according to the cell query and the perturbation’s CTD bias. A residual representation formed from the summation of attention output and the original encoded single cell query is passed through a fusion multi-layer perceptron (MLP) and output head to generate a log2 fold change (LFC) prediction per gene (See **Methods**). Together, EPPT provides a post-training framework that incorporates perturbation-relevant biological priors to contextualise foundation model embedding information, with the intent to accurately predict gene expression changes at the single cell level.

### 2.2 Evaluating EPPT performance

To evaluate EPPT’s perturbation prediction competency on unseen drug perturbations, we iteratively held out drugs from the Sci-Plex-3 training dataset, and assessed EPPT’s Huber loss performance versus simple, machine learning (ML), and foundation model baselines. EPPT significantly outperformed all comparators, across all leave-one-drug-out (LODO) folds (**Figure 2A**). When evaluated across all 33 folds, k nearest neighbour (kNN) baselines performed similarly regardless of embedding source. PCA and scGPT embedding kNN baselines were not significantly different from the context mean or random embedding negative controls. Notably, the GenBio STRING-GNN embedding kNN baseline outperformed all methods bar EPPT. Averaging each method’s Huber loss performance over the full 33 folds found that EPPT had the best performance (Rank 1.0, e.g. lowest Huber loss) amongst all comparators (**Figure 2B**).

**Figure 2.**
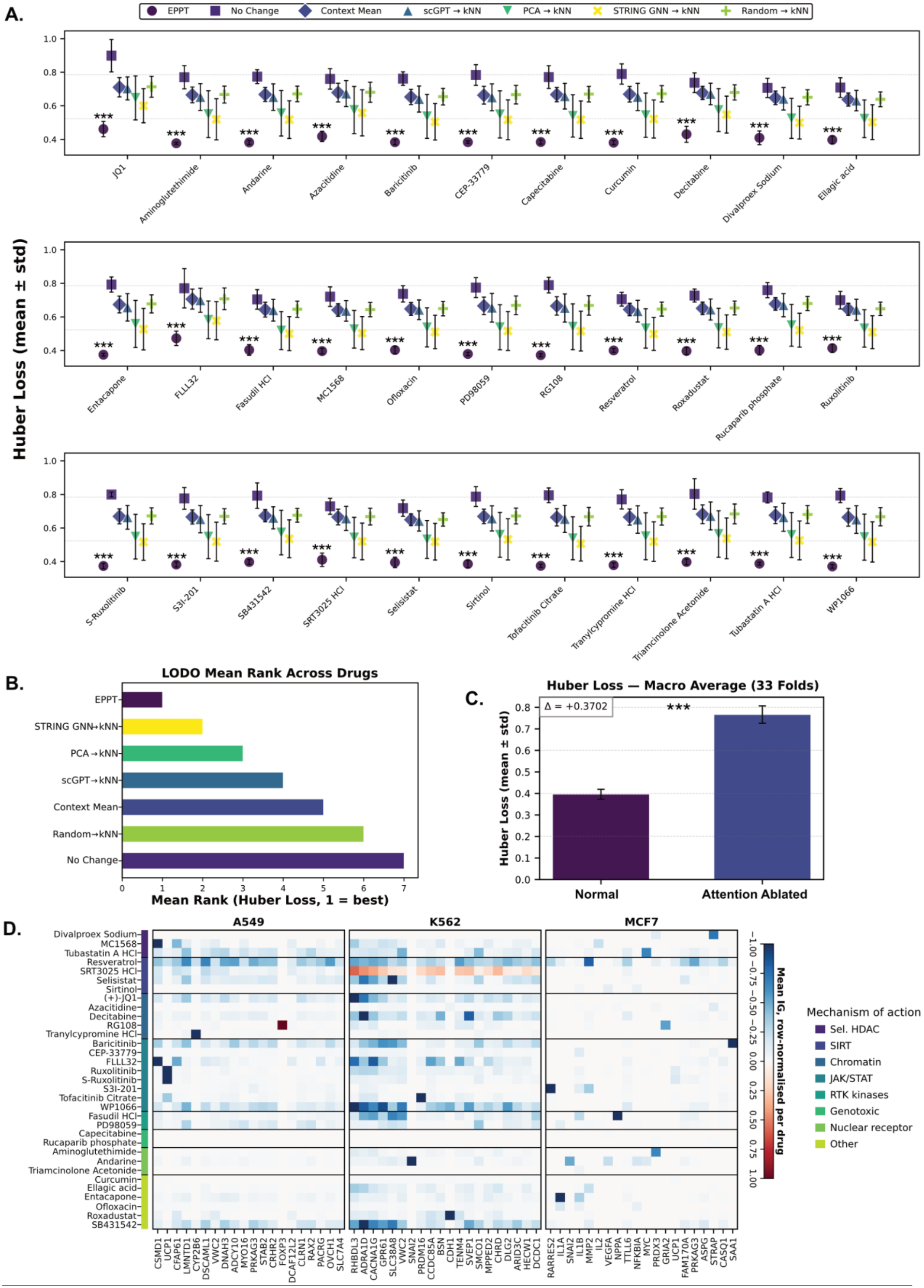
EPPT outperforms baseline methods across Sci-Plex-3 LODO folds. (**A**) Mean ± standard deviation Huber loss across test-sequestered cells, over 33 randomly selected independent leave-one-drug-out folds. Huber *δ* = 1. *** denotes Holm adjusted p <0.001. (**B**) Mean Huber-loss rank across 33 LODO folds. 1 = best possible rank, 7 = lowest possible rank. (**C**) Mean Huber loss in EPPT with its attention mechanism present versus EPPT with the attention mechanism ablated. Δ refers to the difference in mean Huber loss between EPPT (normal) and EPPT (ablated). (**D**) A heatmap describing the mean Integrated Gradients (IG) values for the global top-20 genes per cell type label in the Sci-Plex-3 training dataset. Drugs are grouped by mechanism of action, or target.

EPPT’s multi-headed cross-attention is an integral mechanism of the framework, as it supplies contextual biological information to the single cell FM generated cell embeddings. To understand the influence EPPT’s attention mechanism had on prediction accuracy, we ablated the cross-attention embedding output across all Sci-Plex-3 folds (**Figure 2C**). Averaged across all 33 iterations, EPPT with the attention mechanism ablated was markedly worse at perturbation prediction (measured through Huber loss), compared to EPPT with the attention mechanism.

The EPPT framework was built with the intention of developing a method of chemical exposure perturbation prediction that could account for the individual chemical constituents of an environmental exposure (here referred to as composite sub-exposures). As part of EPPT we have developed an explainability approach that, through the calculation of Integrated Gradients (IG), allows the user to correlate sub-exposures to specific gene LFCs [30]. At the time of writing, comprehensive single cell RNA sequencing exposure datasets have not been developed, so to exemplify this feature we manually grouped Sci-Plex-3 drugs by their method of action. In exposure dataset scenarios we would recommend grouping by CTD chemical ancestor, or splitting specific exposures into sub-exposure groupings. Stratified by cell type, EPPT calculates the top-n global (**Figure 2D**), or per drug (**Supplementary Figure 2**) informative genes ranked by average IG within each cell type x perturbation grouping. Our intention here is to enable the identification of genes of interest for downstream investigation, and to attribute aspects of a cell’s perturbation response to certain sub-exposures.

To better understand EPPT’s predictive performance on perturbation responsive genes, we calculated a suite of metrics to assess EPPT’s performance in terms of effect-size prediction error, differentially expressed gene (DEG) identification, and response concordance. Previously it has been shown that gene perturbation model precision-based rankings are sensitive to DEG significance estimates [31]. Because of this, we opted for a simple bidirectional |LFC| > 1 threshold to define DEGs (see **Methods**). EPPT achieved the lowest pooled and negative-tail Huber loss among all evaluated methods (**Table 1**), consistent with its whole-transcriptome performance (**Figure 2A**). However, all predictive methods, including EPPT, had higher positive-tail Huber loss than the No Change baseline. Across the 33 Sci-Plex-3 folds, EPPT achieved significantly higher mean AUPRC than all comparators in both pooled and directional evaluations, indicating better DEG identification. EPPT also achieved the highest mean Spearman’s rho in pooled and directional evaluations, although ultimately its positive-tail rank concordance was weak (**Table 2**). EPPT’s mean pooled and positive-tail Pearson r values were slightly below those of STRING GNN – kNN, but higher than the remaining baselines.

**Table 1.** Mean ± std pooled and sign-stratified model LFC predictive performance in differentially expressed genes (|LFC| >1) across all 33 folds of the Sci-Plex-3 training dataset. N = 33. Underlined values indicate the best method result in class, * indicates value significance versus all other baselines (Holm corrected, p<0.001). -ve denotes negative, +ve denotes positive.

| **Method** | **Huber (pooled)** | **Huber (+ve tail)** | **Huber (-ve tail)** | **AUPRC (pooled)** | **AUPRC (+ve tail)** | **AUPRC (-ve tail)** |
|---|---|---|---|---|---|---|
| EPPT | 1.37 ± 0.05* | 4.05 ± 0.17 | 0.61 ± 0.09* | 0.87 ± 0.02* | 0.51 ± 0.03* | 0.88 ± 0.02* |
| No Change | 3.34 ± 0.08 | 1.83 ± 0.05 | 3.76 ± 0.08 | 0.23 ± 0.01 | 0.06 ± 0.01 | 0.19 ± 0.01 |
| Context Mean | 2.28 ± 0.03 | 3.24 ± 0.10 | 2.02 ± 0.05 | 0.73 ± 0.01 | 0.32 ± 0.01 | 0.71 ± 0.01 |
| scGPT → kNN | 2.26 ± 0.03 | 3.25 ± 0.10 | 1.98 ± 0.05 | 0.73 ± 0.01 | 0.33 ± 0.01 | 0.72 ± 0.02 |
| PCA → kNN | 2.00 ± 0.03 | 3.21 ± 0.10 | 1.66 ± 0.07 | 0.79 ± 0.02 | 0.41 ± 0.02 | 0.79 ± 0.02 |
| STRING GNN → kNN | 2.29 ± 0.03 | 3.23 ± 0.10 | 2.03 ± 0.05 | 0.82 ± 0.02 | 0.46 ± 0.02 | 0.83 ± 0.02 |
| Random → kNN | 1.91 ± 0.03 | 3.27 ± 0.11 | 1.53 ± 0.07 | 0.72 ± 0.01 | 0.31 ± 0.01 | 0.70 ± 0.01 |
|  |  |  |  | *Prev: 0.23 ± 0.01* | *Prev: 0.06 ± 0.01* | *Prev: 0.19 ± 0.01* |

**Table 2.** Mean ± std pooled directional correlation-based model predictive performance in differentially expressed genes (|LFC| >1) across all 33 folds of the Sci-Plex-3 training dataset. N = 33. Underlined values indicate the best method result in class, * indicates value significance versus all other baselines (Holm corrected, p<0.001). -ve denotes negative, +ve denotes positive.

| **Method** | **Spearman rho (pooled)** | **Spearman rho (+ve tail)** | **Spearman rho (-ve tail)** | **Pearson r (pooled)** | **Pearson r (+ve tail)** | **Pearson (-ve tail)** |
|---|---|---|---|---|---|---|
| EPPT | 0.30 ± 0.05* | −0.06 ± 0.06* | 0.18 ± 0.07* | 0.42 ± 0.03 | 0.07 ± 0.07 | 0.59 ± 0.04* |
| No Change | — | — | — | — | — | — |
| Context Mean | 0.20 ± 0.04 | −0.14 ± 0.06 | 0.14 ± 0.06 | 0.29 ± 0.02 | 0.01 ± 0.06 | 0.43 ± 0.03 |
| scGPT → kNN | 0.19 ± 0.04 | −0.13 ± 0.06 | 0.13 ± 0.06 | 0.29 ± 0.02 | 0.02 ± 0.06 | 0.42 ± 0.03 |
| PCA → kNN | 0.19 ± 0.05 | −0.12 ± 0.06 | 0.02 ± 0.07 | 0.39 ± 0.02 | 0.04 ± 0.07 | 0.49 ± 0.02 |
| STRING GNN → kNN | 0.20 ± 0.05 | −0.10 ± 0.07 | 0.00 ± 0.07 | 0.42 ± 0.02 | 0.08 ± 0.08* | 0.52 ± 0.03 |
| Random → kNN | 0.19 ± 0.04 | −0.14 ± 0.06 | 0.14 ± 0.06 | 0.28 ± 0.02 | 0.01 ± 0.06 | 0.41 ± 0.03 |

It should be noted that positive-tail effect-size prediction and response concordance was limited across all methods assessed on the Sci-Plex-3 dataset. All baseline methods were more prone to misclassifying positive tail DEGS as negative (LFC < -1), whilst EPPT was more prone to misclassifying positive tail DEGs as ‘none’ (|LFC| < 1) (**Table 2, Supplementary Figure 1A**). Across all folds in the Sci-Plex-3 and D-SPIN training datasets, downregulated DEGs were more numerous on average than upregulated DEGs (Sci-Plex-3 dataset mean downregulated DEGs: 6642 ± 543, mean upregulated DEGs: 1883 ± 241. D-SPIN dataset mean downregulated DEGs: 6787 ± 769, mean upregulated DEGs: 1587 ± 375). Although untested, this directional imbalance could potentially have contributed to the observed differences in predictive performance. Together, these results indicate that EPPT has improved DEG identification and improved pooled and negative-tail effect-size prediction relative to the evaluated simple, ML, and FM baselines. While positive-tail concordance remained weak across all methods, EPPT outperformed every comparator in rank concordance and negative-tail linear concordance, and matched the strongest baseline (STRING GNN – kNN) in pooled linear concordance.

To further assess EPPT’s predictive performance we evaluated it on D-SPIN, a human peripheral blood mononuclear cell (PBMC) drug perturbation dataset [38]. Using the D-SPIN training dataset, we again employed a LODO train/validation/test approach. Over all 33 investigated perturbations (across 4 cell type labels, see **Methods**) EPPT had significantly lower mean Huber loss, exhibited better DEG identification against comparison methods, and had more accurate DEG ranking (**Figure 3A, Supplementary Table 1, Supplementary Table 2**). Ranking Huber loss metrics across all methods, we once again found EPPT to place highest across all 33 LODO folds tested on the D-SPIN dataset (**Supplementary Figure 3A**).

**Figure 3.**
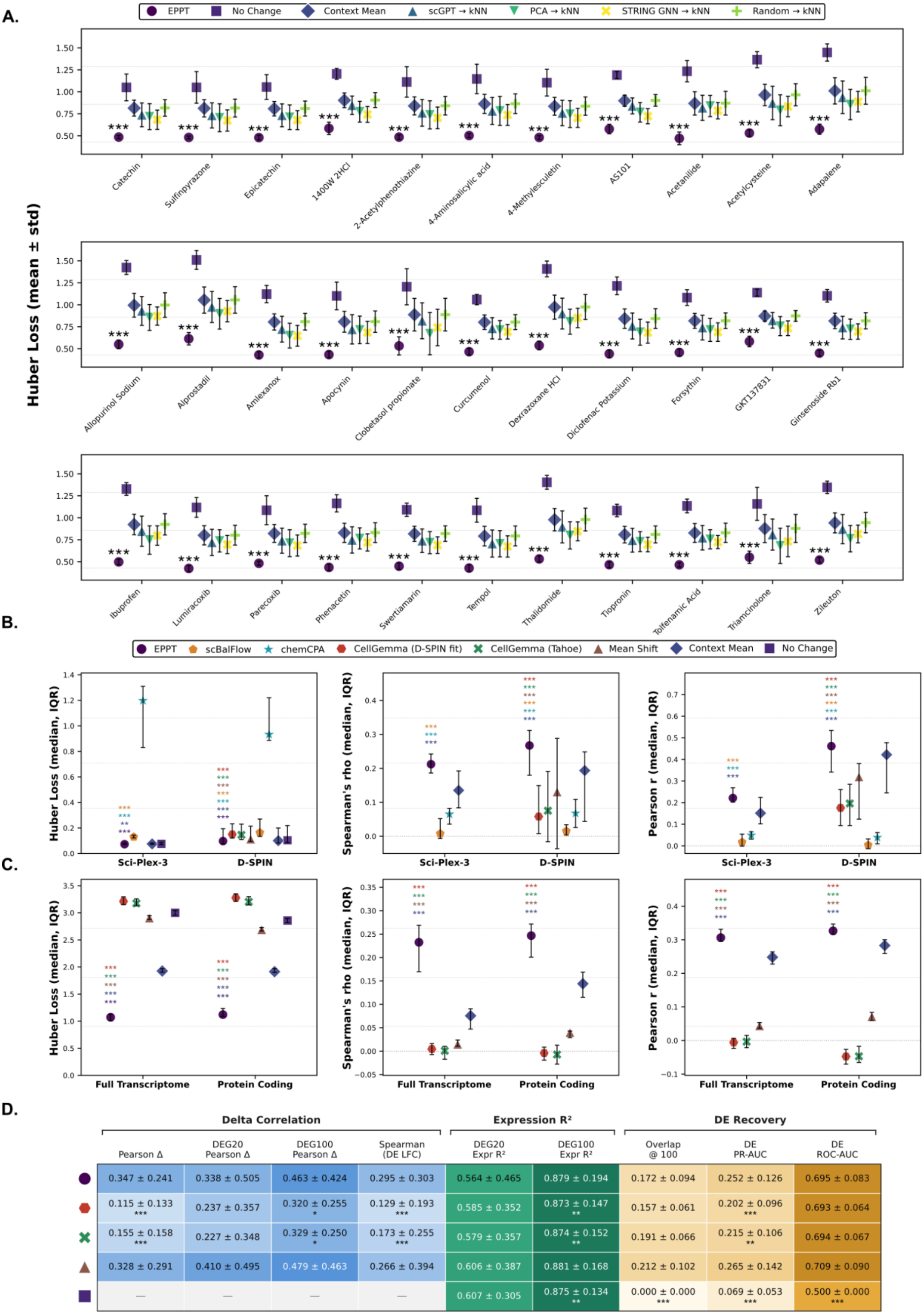
EPPT outperforms state-of-the-art perturbation models and foundation models across independent datasets. (**A**) Mean ± standard deviation Huber loss across test-sequestered cells, over 33 randomly selected independent leave-one-drug-out (LODO) folds. Huber *δ* = 1. (**B**) Suite 1: Huber loss, Spearman’s rho, Pearson r calculated on 2,000 dataset specific highly variable genes, averaged across 33 LODO folds (per dataset). Here EPPT is compared to baseline, an established single-cell drug perturbation prediction method (chemCPA), a SOTA task method (scBalFlow) and SOTA FM (CellGemma). CellGemma’s stage 2 ExpressionDecoder was fit on either D-SPIN or Tahoe datasets. (**C**) Suite 2: |LFC| >1 derived DEG pooled Huber loss, Spearman’s rho, Pearson r metrics for the D-SPIN dataset comparing EPPT, CellGemma and control baselines (Mean Shift, Context Mean). (**D**) Suite 3: Arc Institute cell-eval metrics on the D-SPIN dataset comparing EPPT, CellGemma, and control baselines. EPPT incurs an inverse-transformation penalty as its LFC predictions are exponentially inverted into log1p expression space. IQR: interquartile range (25^th^-75^th^ percentile). * denotes Holm-adjusted significance between EPPT and that comparator (* p < 0.05, ** p < 0.01, *** p < 0.001).

Previously it has been suggested that model metrics can be inflated through the sharing of control estimates across model training/prediction and evaluation [39]. Although control cells were partitioned across train, validation and test sets during training, the original Sci-Plex-3 LODO evaluation calculated held-out LFC targets using the training control references. Specifically, limited plate-level replication in Sci-Plex-3 meant that the train/validation/test split could not provide sample-matched evaluation controls for every held-out drug and cell line. LODO evaluation therefore shared a control reference with model training. Our primary goal in applying EPPT to the D-SPIN dataset was to illustrate performance consistency across datasets and for this reason we opted to perform LODO comparisons on shared control references akin to our Sci-Plex-3 analysis. However, the D-SPIN training dataset contained enough control samples to reliably sequester unique controls for the LODO evaluation. To account for the arguments made by Nicol et al., (2026), we re-analysed the D-SPIN dataset folds with controls separated from the training controls at the sample batch level. Mean Huber loss across all genes worsened for every method bar the No Change baseline. Although worse than the unadjusted D-SPIN results, EPPT achieved the lowest Huber loss in 23/33 folds and retained the best mean rank across all methods (**Supplementary Figure 3B**). EPPT’s lower performance here was unsurprising, given that it uses control cell representations as a baseline comparator against query cells as part of the model’s method of perturbation prediction.

We evaluated EPPT’s chemical perturbation prediction capabilities against established (chemCPA) and state-of-the-art (SOTA) (scBalFlow) task specific models. Across both Sci-Plex-3 and D-SPIN datasets, EPPT outperformed chemCPA and scBalFlow at prediction accuracy (Huber loss), rank order response concordance (Spearman’s rho), and linear response concordance (Pearson r) (**Figure 3B**). EPPT was the only predictive model to consistently surpass the context mean baseline. Together, these results demonstrate that EPPT achieves superior unseen-drug generalisation relative to current chemical perturbation prediction task methods.

Finally, we compared EPPT’s chemical perturbation prediction capabilities against Google DeepMind’s CellGemma, a finetune of their Gemma 4 E4B LLM, which combines SMILES chemical, STRING DB interactome and single cell representations to predict gene expression following chemical, genetic, and immunological perturbation [40]. We evaluated EPPT and CellGemma against the D-SPIN dataset (which was absent from CellGemma’s fine-tuning corpus) via three suites of metrics, across all 33 LODO folds. Following CellGemma’s official protocol, its ExpressionDecoder was retrained on each fold’s D-SPIN train split prior to evaluation, and tested alongside a zero-shot baseline using their pretrained Tahoe ExpressionDecoder (see **Methods**).

Across 33 LODO folds, EPPT significantly outperformed both CellGemma variants at single cell chemical perturbation prediction. In suite 1 (chemCPA and scBalFlow 2,000 HVGs training objective. **Figure 3B**), EPPT surpassed CellGemma in Huber loss, Pearson r, and Spearman’s rho. In suite 2 (EPPT’s full transcriptome and protein coding pooled |LFC| > 1 DEG objectives. **Figure 3C**): EPPT outperformed CellGemma and all control baselines in Huber loss, Pearson r, and Spearman’s rho. In suite 3 (Arc Institute cell-eval metrics [41], evaluated in CellGemma’s native log1p expression-shift space. **Figure 3D**), EPPT significantly outperformed the D-SPIN and Tahoe calibrated CellGemma ExpressionDecoders on Pearson Δ, DEG100 Pearson Δ, Spearman DE (LFC), DEG100 expression *R*^2^, and DE PR-AUC, and was statistically indistinguishable on the remaining metrics. CellGemma failed to significantly outperform EPPT on any suite 3 metric.

Whilst CellGemma significantly underperformed its own Mean Shift prior on nearly every metric across all three suites, EPPT decisively beat Mean Shift in suites 1, 2, and matched it on 6/9 suite 3 metrics. Because EPPT predicts log2 fold changes, while cell-eval operates in log1p expression-shift space, evaluating EPPT in suite 3 required exponentially inverting its predictions to log1p expression. This meant EPPT incurred an inverse-transformation penalty (see **Methods**). Training a dedicated log1p readout head would likely eliminate this penalty, though this was outside the scope of our study. Taken together, even when evaluated outside its native prediction space, EPPT outperforms a current state-of-the-art FM on unseen chemical perturbations.

## 3. Discussion

Here we introduce EPPT, a trainable cell type perturbation-aware model-fusion framework designed to predict gene expression fold change for individual cells in response to chemical perturbations, guided by biological priors. Together, our results show that EPPT delivers state-of-the-art unseen-drug perturbation prediction across distinct cellular contexts. EPPT outperforms machine learning and foundation model baselines as well as established, state-of-the-art chemical, and state-of-the-art foundation model perturbation prediction methods.

EPPT shows that the integration of pretrained cell representations and complementary curated biological knowledge is an effective technique in chemical perturbation response modelling. EPPT is not the first method to collate FM representations with biological or chemical priors, but its ability to outperform SOTA task and FM methods shows improved performance over previous approaches [33, 34, 41]. As the field begins to understand and overcome the scaling problem in biological FM generation, future research and development of unimodal FMs may see improvements in cellular perturbation prediction [6, 42]. However, as observed in EPPT and as reported in CellGemma, perturbation prediction clearly depends not only on the depth of pretraining, but how pretrained representations are conditioned on, and incorporate, task-relevant biological information [40].

Despite EPPT’s overall success, it does have limitations. For example, across both datasets DEG response concordance was unsatisfactory: with it either statistically indistinguishable, or worse than, GenBio’s STRING GNN – kNN [33]. Moreover, upregulated DEG prediction was poor amongst all methods. In both the D-SPIN and Sci-Plex-3 datasets we observed that the per-perturbation negative DEG signature was around 3-fold greater than the positive DEG signature. The prior literature suggests that small molecule perturbations are largely downregulatory, particularly in the case of genes associated with cell-cycle and proliferation pathways [6, 42]. This creates a problem for trained perturbation prediction models: if the strongest signature is one of gene downregulation, learned representations may tend towards a general downregulatory signal as part of loss minimisation. It is unclear whether perturbation prediction methods should synthetically balance positive and negative DEG signatures within perturbation datasets, or if datasets designed for perturbation model training need better representations of perturbations that generate upregulated DEGs.

To better understand the chemical Exposome, perturbation response prediction models should have functionality to assess concurrent exposure influence on gene expression. This is particularly important if perturbation modelling is to be used to direct wet-lab experimentation into exposure perturbation. In the case of the Exposome, such insight would help disentangle multi-factorial exposure impacts on gene expression, cellular perturbation, and downstream drivers of disease. Whilst EPPT features an explainability module, we have only been able to show it as a proof of concept. Future work in generating an exposure specific chemical perturbation dataset would help cement both our explainability module and enable better *in silico* representation of cellular responses to chemical exposures.

## 4. Methods

### 4.1 Datasets, preprocessing, and experimental partitions

The Sci-Plex-3 and D-SPIN PBMC datasets were used for EPPT training and method comparison [1, 38]. Here, the Sci-Plex-3 training dataset was limited to 10 µM dose perturbations and their DMSO controls, equating to 52 sample plates across the A549, K562, MCF7 cell lines. The D-SPIN training dataset excluded time course, CD3 and combinatorial perturbations. Both dataset’s drug corpuses were filtered down to those that had exact (or synonymous) labels matching chemicals within the Comparative Toxicogenomics Database (CTD) [43]. Originally, we tested a bi-phasic training scheme on the Sci-Plex-3 dataset, whereby phase 1 labels were restricted to CTD-matched perturbations labels above the 75^th^ percentile of per perturbation cell counts across the 130 unique labels. Phase 2 was comprised of the lower-coverage remainder. Pre-flight testing of the Sci-Plex-3 dataset found that phase 2 training meaningfully pulled the model towards the mean and degraded the phase 1 high-data class. Because of this, we restricted Sci-Plex-3 training, and subsequent unseen-drug LODO testing, to the 33 phase 1 informative drugs. Training and unseen-drug LODO testing on the D-SPIN dataset was done as a single phase, incorporating all 180 CTD-matched perturbation labels.

### 4.2 GNN generation

Gene level biological priors were encoded as pretrained graph neural network (GNN) embeddings over two human gene-relationship graphs. Both GNNs were built using GenBio’s STRING GNN codebase [33].

A protein–protein interaction graph was constructed from STRING v12.0 [36], filtered at a combined confidence threshold of 300 (out of 1000) with adaptive rescue of edges required to preserve minimum node connectivity (20), retaining 3.38M edges (24.7%). Similarly, a transcription-factor–gene graph was taken from TRRUST as raw unweighted edges.

Each graph was embedded with a 3-layer GCN (512 hidden dimensions) trained with a link-prediction objective (STRING weighted by combined score, dropout 0.1, 120 epochs. TRRUST unweighted, dropout 0.3, 500 epochs. Batch size 4096. Adam optimiser, learning rate 1e-3, early stopping), after which node embeddings were frozen. Within EPPT, final node embeddings from both graphs were concatenated over the union of their gene sets, and zero-padded where a graph lacked a node.

### 4.3 Model parameters

#### 4.3.1 scGPT

Cell states were embedded with scGPT using the scgpt_human checkpoint (accessed via the Therapeutics Data Commons model server) as a frozen encoder [27]. Processed cells derived from either the Sci-Plex-3 or D-SPIN dataset were tokenised against the scGPT gene vocabulary (zero-expression genes stripped per cell, batched with padding, 64 cells per batch) and embedded into a 512 dimensional cell-state vector. No fine-tuning was performed. Embeddings were computed once per dataset and cached.

#### 4.3.2 BulkFormer

Gene-context embeddings were extracted from bulk RNA sequencing Transcripts Per Kilobase Millions (TPMs) via BulkFormer (Sci-Plex-3: E-GEOD-26284, E-MTAB-4101, E-MTAB-4729). D-SPIN: Database of Immune Cell Expression (DICE, accession: phs001703.v1.p1)) [35, 44]. DICE bulk RNA sequencing embeddings were limited to the D-SPIN ‘cell_type_coarse’ labels ‘CD8T’, ‘CD4T’, ‘Myeloid’, and ‘B_cell’. D-SPIN ‘NK’ and ‘Other’ labels (and their corresponding cells) were dropped from training as ‘Other’ is a designated artifact label, and ‘NK’ cell per-perturbation coverage was insufficient for reliable lineage-stratified targets. For each dataset, bulk RNA sequencing TPM profiles were aligned and embedded once. Prior to training, matched cell type embeddings were averaged to capture cell type sentiment. At EPPT training, averaged embeddings were concatenated with the GNN node features according to the cell type label.

#### 4.3.3 EPPT

EPPT comprises a cross-attention hub and an MLP decoder with dataset specific output heads (∼3.49M parameter backbone, plus output and gating heads). The attention hub performs 8-head cross-attention (model dimension matches single cell FM embedding dimension, in this case 512, and a head dimension of 64) of a single cell query token over the gene context nodes (1,667-dimensional STRING GNN, TRRUST GNN, and BulkFormer embeddings aligned to the STRING–TRRUST node union of *L*_*k*_ = 19,317 genes), tuned by the soft logit bias described below. Queries (*q*) and keys (*k*) are computed from the single cell FM cell embedding (forming a single query token per cell) and projected gene nodes via LayerNorm–Linear–Dropout blocks. Values (*v*) are computed from the projected GNN gene nodes via a LayerNorm–SwiGLU–Dropout block.

Perturbation priors are inserted via an additive, size-normalised soft logit bias 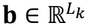 broadcast to attention heads prior to softmax. For a given perturbation and its gene list let *ℳ* ⊂ {1, …, *L*_*k*_} denote the *N*_list_ nodes present within the gene list, and *N*_non-list_ = *L*_*k*_ − *N*_list_ the background nodes. Logit biases were assigned via the following:

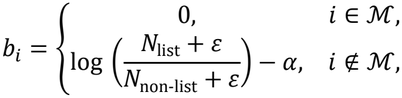

*ε* = 10^−6^ acts as a stabilisation constant to stop division by zero errors, *α* is a global learnable scalar parameter initialised at zero. The log ratio term normalises for CTD gene list size variation across compounds. At initialisation (*α* = 0) attention is equal between foreground and background genes irrespective of *N*_*list*_ size. During training, *α* learns the global foreground-background attention bias. For unperturbed control cells (where their perturbation vector is assigned 0), the attention output is additionally zeroed prior to the residual connection (*h* = *q* + Attn(*q, k, v*; *b*)) to ensure that unperturbed cells only project cell derived query embeddings without perturbation priors.

The decoder trunk is a 512*→*512*→*512 MLP (GELU, dropout 0.1, LayerNorm), followed by a per dataset linear output head (512*→n*_*genes*_) producing the base LFC prediction. An additive gated control prior then corrects this prediction. Specifically, a single shared MLP (1*→*512*→*1) maps each gene’s log-transformed train-only control expression to a scalar correction, while a per-gene sigmoid gate over the fused representation controls how much of that correction is applied. The correction MLP’s final layer is zero-initialised and the gate bias starts at −2.0, so the pathway is inert at initialisation and learns only where control information helps.

EPPT was trained with Huber loss (*δ* = 1) using AdamW (learning rate: 1e-4, logit bias parameter *α*: 1e-2, weight decay: 1e-2), a 2,000-step linear warmup followed by cosine decay, gradient-norm clipping at 5.0, and batch size 64.

### 4.4 Pseudobulk LFC calculation

For each gene *g*, we calculated the LFC, *ℓ*_*g*_, from the perturbed and control pseudobulk mean expression values within each cell type, denoted by 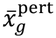 and 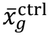, respectively. We added a stabilising constant (*ε* = 10^−6^) to both expression values before calculating their ratio.

To mitigate *ε* induced LFC noise, we applied an expression dependent soft compression rule to obtain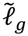. Compression was applied when a given gene’s mean pseudobulk control or perturbed expression was below the expression floor *f*, and the absolute LFC exceeded the threshold *K*. For genes meeting both conditions, we replaced the LFC magnitude with *K* + ln(1 + |*ℓ*_*g*_| − *K*), preserving its direction using the sign function, sgn(*ℓ*_*g*_). All remaining LFCs were unchanged. The parameters *f* and *K* were calibrated using Erhard ΨLFC posterior estimates and their 95% empirical Bayes credible intervals [45].

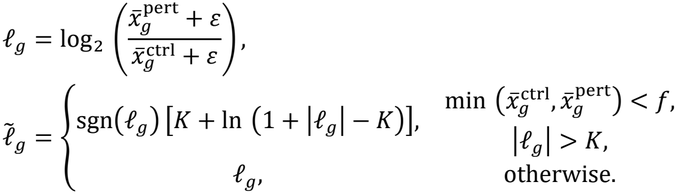

*f* and *K* were calculated prior to training, with a minimum *K*=2. Sci-Plex-3 (*f*=0.03, *K*=2.59), D-SPIN (*f*=0.03, *K*=2.00).

### 4.5 Comparison Baseline, Machine Learning, and Foundation Models

EPPT was compared against six baselines: No Change, Context Mean, scGPT – kNN, PCA – kNN, Random – kNN and STRING GNN – kNN. Baseline regressors were fit against a run’s EPPT training split and evaluated against the same test partition as EPPT. In LODO testing, the held-out drug was excluded from baseline fitting. The No Change baseline predicted zero LFC for every gene. The Context Mean baseline predicted each gene’s mean LFC across training cells and applied it on a per-cell basis to the test partition. The scGPT – kNN baseline used the same scGPT cell embeddings supplied to EPPT. PCA – kNN used the first 100 principal components of the processed expression matrix. PCA was fit on the training partition only. Random – kNN used cell embeddings sampled independently from a standard normal distribution as a negative control. The STRING GNN–kNN baseline used the STRING GNN embeddings described above. As per Cole et al., (2026), all kNN baselines used a common prediction pipeline comprising feature standardisation, PCA with 100 components and kNN regression with Euclidean distance. Each predicted LFC profile was the unweighted mean of the target profiles associated with the nearest training cells. The number of neighbours was selected from *k* ∈ {20, 40, 60, 80, 100} using shuffled fivefold cross validation within the training partition, maximising mean validation *R*^2^. The selected pipeline was then refitted using the complete training partition before test prediction.

EPPT was compared to two current chemical perturbation prediction task methods: chemCPA and scBalFlow [21, 24]. Both chemCPA and scBalFlow were trained from scratch per LODO fold using EPPT’s train/validation/test pipeline against 2,000 highly variable genes (HVGs). The HVG set was filtered to only include genes above the dataset specific LFC compression floor, in all cell types, on training split cells, and then calculated via scanpy’s sc.pp.highly_variable_genes. Canonical RDKit SMILES were curated for all active compounds, with chemical feature filtering and scaling fit strictly on training split drugs. Both models used their published default architectures, chemical featurisation and optimisation hyperparameters, with validation early stopping (scBalFlow Stage 1/2: max 120/40 epochs, patience 10/5; chemCPA: max 80 epochs, patience 8) and zero-dose masking on chemCPA’s amortised doser for control cells. To ensure a fair comparison, predicted single cell perturbation expression profiles were clipped at zero and converted to tail compressed pseudobulk LFC, using the identical train control reference and compression parameters as per EPPT.

EPPT was also benchmarked against Google DeepMind’s CellGemma (google/cellgemma-e4b) across 33 D-SPIN LODO folds (14,501 of 21,145 genes matched to CellGemma’s protein coding vocabulary) [40]. Sci-Plex-3 was excluded because it was part of CellGemma’s fine-tuning corpus. All CellGemma baselines, HVG selections, and calibrated decoders were restricted to EPPT’s train/validation/test partitions. Stage 1 residual DEG lists were generated with the frozen cellgemma-e4b model using the official prompt template, Gemma 4 turn format, and sampling parameters supplying each drug label, RDKit-canonicalised SMILES, and D-SPIN’s maximum screening concentration (10 μM). Continuous log1p(CP10K) expression profiles were reconstructed from the cached Stage 1 token sequences using both the official zero-shot small-molecule Tahoe decoder (CellGemma (Tahoe)), and a D-SPIN calibrated decoder (CellGemma (D-SPIN fit)) following CellGemma’s ‘new assay guidance’ [40].

### 4.6 Evaluation Suites, Space Conversion, and Statistical Testing

EPPT, CellGemma, Mean Shift (per cell type-fold-train perturbed mean with zero LLM residual), Context Mean (fold-train global mean compressed LFC), and No Change were evaluated across three suites:

**Suite 1 (2,000 non-floor HVGs):** identical fold-train HVG panel and compressed LFC metrics (Huber loss, Pearson r, Spearman’s rho) used for chemCPA and scBalFlow.

**Suite 2 (EPPT** |**LFC**| **> 1):** Huber loss, Pearson r, and Spearman’s rho in EPPT’s native tail-compressed LFC space over strongly perturbed genes (|LFC| > 1). Compared over the full transcriptome (21,145 genes), or protein coding genes only (14,501 genes).

**Suite 3 (Arc Institute cell-eval [41]):** evaluated across all 14,501 protein coding genes in CellGemma’s native log1p(CP10K) expression-shift space. Correlation metrics for No Change were treated as undefined.

For suite 1 and 2, CellGemma and Mean Shift log1p predictions were converted into EPPT’s tail-compressed LFC space using the same pseudobulk and tail-compression transform used to compute EPPT’s LFC targets. For suite 3, EPPT’s per cell type mean LFC predictions 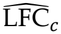 were exponentially inverted into log1p(CP10K) expression via 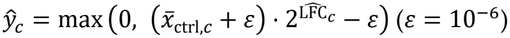. Because 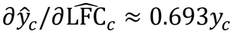, uniform LFC errors were amplified proportionally to baseline abundance (and asymmetrically via convexity of 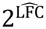), disproportionately penalising EPPT on highly expressed genes enriched among top Wilcoxon DEGs.

Per dataset, all methods were compared across the same 33 held-out drugs. Paired fold differences were assessed for normality via Shapiro-Wilk test. Statistical significance was calculated via either two-sided paired Student’s t-tests (when Shapiro-Wilk p ≥ 0.05) or two-sided Wilcoxon signed-rank tests (when Shapiro-Wilk p < 0.05), with Holm–Bonferroni correction within each metric family (α = 0.05).

## Data Availability

All data and model checkpoints used to generate this manuscript can be accessed via Zenodo (DOI: 10.5281/zenodo.24528756).

## Code Availability

EPPT and data generating scripts are hosted in the GitHub repository: https://github.com/moxie-mrc-core-exposome/eppt

## Author contributions

Rufus H. Daw (Conceptualisation, Data curation, Investigation, Methodology, Software, Visualisation, Writing—original draft, Writing—review & editing). Magnus Rattray (Conceptualisation, Methodology, Funding acquisition, Supervision, Writing—review & editing).

## Funding

This work was funded by the Medical Research Council (MRC) Centre of Research Excellence in Exposome Immunology [UKRI/MR/B000935/1]. R.H.D. is a Senior Biomedical Data Scientist at the MRC Centre of Research Excellence in Exposome Immunology. M.R. is supported by a Wellcome Trust award (227415/Z/23/Z) and acknowledges support from UKRI-EPSRC (EP/Y028805/1).

## Competing interests

None declared.

## Artificial Intelligence (AI) declaration

Microsoft Copilot was used to improve manuscript grammar and phrasing. Microsoft Visual Studio Code Copilot chat was used for coding assistance.

## Notes

https://doi.org/10.5281/zenodo.24528756

### Competing Interest Statement

The authors have declared no competing interest.

## References

1. Srivatsan, S.R., et al., Massively multiplex chemical transcriptomics at single-cell resolution. Science, 2020. 367(6473): p. 45–51.

2. Dixit, A., et al., Perturb-Seq: Dissecting Molecular Circuits with Scalable Single-Cell RNA Profiling of Pooled Genetic Screens. Cell, 2016. 167(7): p. 1853–1866.e17.

3. Datlinger, P., et al., Pooled CRISPR screening with single-cell transcriptome readout. Nature Methods, 2017. 14(3): p. 297–301.

4. McFarland, J.M., et al., Multiplexed single-cell transcriptional response profiling to define cancer vulnerabilities and therapeutic mechanism of action. Nature Communications, 2020. 11(1): p.4296.

5. Dimitrov, D., et al., Interpretation, extrapolation and perturbation of single cells. Nature Reviews Genetics, 2026. 27(5): p. 349–370.

6. Subramanian, A., et al., A Next Generation Connectivity Map: L1000 Platform and the First 1,000,000 Profiles. Cell, 2017. 171(6): p. 1437–1452.e17.

7. Lotfollahi, M., et al., Predicting cellular responses to complex perturbations in high-throughput screens. Molecular Systems Biology, 2023. 19(6): p. MSB202211517.

8. Menden, M.P., et al., Machine Learning Prediction of Cancer Cell Sensitivity to Drugs Based on Genomic and Chemical Properties. PLOS ONE, 2013. 8(4): p. e61318.

9. Zhang, X., et al., Drug target prediction from perturbation transcriptomics via a biological function-guided hypergraph siamese network. Bioinformatics, 2026. 42(8): p. btag475.

10. Conci, R., et al., Single-cell perturbation prediction near experimental reproducibility with GENESIS. bioRxiv, 2026: p. 2026.10.30.763081.

11. Wild, C.P., The exposome: from concept to utility. International Journal of Epidemiology, 2012. 41(1): p. 24–32.

12. Miller, G.W. and D.P. Jones, The Nature of Nurture: Refining the Definition of the Exposome. Toxicological Sciences, 2014. 137(1): p. 1–2.

13. Wan, M., et al., Exposomics: a review of methodologies, applications, and future directions in molecular medicine. EMBO Molecular Medicine, 2025. 17(4): p. 599–608.

14. Khan, M.F. and H. Wang, Environmental Exposures and Autoimmune Diseases: Contribution of Gut Microbiome. Frontiers in Immunology, 2020. Volume 10 – 2019.

15. Veldhoen, M., et al., The aryl hydrocarbon receptor links TH17-cell-mediated autoimmunity to environmental toxins. Nature, 2008. 453(7191): p. 106–109.

16. Marfella, R., et al., Microplastics and nanoplastics in atheromas and cardiovascular events. New England Journal of Medicine, 2024. 390(10): p. 900–910.

17. Hill, W., et al., Lung adenocarcinoma promotion by air pollutants. Nature, 2023. 616(7955): p. 159–167.

18. Carlin, D.J. and C.V. Rider, Combined exposures and mixtures research: an enduring NIEHS priority. Environmental Health Perspectives, 2024. 132(7): p. 075001.

19. Lotfollahi, M., F.A. Wolf, and F.J. Theis, scGen predicts single-cell perturbation responses. Nature Methods, 2019. 16(8): p. 715–721.

20. Roohani, Y., K. Huang, and J. Leskovec, Predicting transcriptional outcomes of novel multigene perturbations with GEARS. Nature Biotechnology, 2024. 42(6): p. 927–935.

21. Hetzel, L., et al., Predicting cellular responses to novel drug perturbations at a single-cell resolution. Advances in Neural Information Processing Systems, 2022. 35: p. 26711–26722.

22. Yu, H., et al., Perturbnet predicts single-cell responses to unseen chemical and genetic perturbations. Molecular systems biology, 2025. 21(8): p. 960–982.

23. Yu, C., et al., scdfm: Distributional flow matching model for robust single-cell perturbation prediction. arXiv preprint 2602.07103, 2026.

24. Lyu, H. and J. Luo, scBalFlow: a staged flow matching framework for imbalanced single-cell drug perturbation prediction. Bioinformatics, 2026. 42(9): p. btag682.

25. Vaswani, A., et al., Attention is all you need. Advances in neural information processing systems, 2017. 30.

26. DenAdel, A., et al., Evaluating the role of pretraining dataset size and diversity on single-cell foundation model performance. Nature Methods, 2026. 23(7): p. 1447–1457.

27. Cui, H., et al., scGPT: toward building a foundation model for single-cell multi-omics using generative AI. Nature Methods, 2024. 21(8): p. 1470–1480.

28. Theodoris, C.V., et al., Transfer learning enables predictions in network biology. Nature, 2023. 618(7965): p. 616–624.

29. Hao, M., et al., Large-scale foundation model on single-cell transcriptomics. Nature Methods, 2024. 21(8): p. 1481–1491.

30. Ahlmann-Eltze, C., W. Huber, and S. Anders, Deep-learning-based gene perturbation effect prediction does not yet outperform simple linear baselines. Nature Methods, 2025. 22(8): p. 1657–1661.

31. Miller, H.E., et al., Deep learning perturbation models can outperform baselines on calibrated metrics. Nature Biotechnology, 2026.

32. Kaplan, J., et al., Scaling laws for neural language models. arXiv preprint 2001.08361, 2020.

33. Cole, E., et al., Foundation Models Improve Perturbation Response Prediction. bioRxiv, 2026: p. 2026.02.18.706454.

34. Bai, D., L. Song, and E.P. Xing, PertAdapt: unlocking single-cell foundation models for genetic perturbation prediction via condition-sensitive adaptation. Bioinformatics, 2026. 42(Supplement_1): p. btag307.

35. Kang, B., et al., BulkFormer: A large-scale foundation model for bulk transcriptomes. Cell Systems, 2026. 17(7).

36. Szklarczyk, D., et al., The STRING database in 2025: protein networks with directionality of regulation. Nucleic Acids Research, 2025. 53(D1): p. D730–D737.

37. Han, H., et al., TRRUST v2: an expanded reference database of human and mouse transcriptional regulatory interactions. Nucleic Acids Research, 2018. 46(D1): p. D380–D386.

38. Jiang, J., et al., D-SPIN constructs regulatory network models from scRNA-seq that reveal organizing principles of perturbation response. Cell, 2026. 189(13): p. 4159–4184.e35.

39. Nicol, P.B., S. Shivakumar, and R.A. Irizarry, Spurious correlation inflates performance in single-cell perturbation prediction. bioRxiv, 2026: p. 2026.05.07.723486.

40. Wang, E., et al., Predicting Transcriptional Responses to Diverse Perturbations with CellGemma. 2026, Google DeepMind.

41. Adduri, A.K., et al., Predicting cellular responses to perturbation across diverse contexts with State. Cell, 2026. 189(19): p. 5914–5931.e20.

42. Szalai, B., et al., Signatures of cell death and proliferation in perturbation transcriptomics data—from confounding factor to effective prediction. Nucleic Acids Research, 2019. 47(19): p. 10010–10026.

43. Davis, A.P., et al., Comparative Toxicogenomics Database: a knowledgebase and discovery tool for chemical–gene–disease networks. Nucleic acids research, 2009. 37(suppl_1): p. D786–D792.

44. Ha, B., et al., Database of Immune Cell EQTLs, Expression, Epigenomics. The Journal of Immunology, 2019. 202(1_Supplement): p. 131.18-131.18.

45. Erhard, F., Estimating pseudocounts and fold changes for digital expression measurements. Bioinformatics, 2018. 34(23): p. 4054–4063.

