## Supplementary Information for "EPPT: Combining foundation models with database knowledge to predict the cellular effect of chemical perturbations"

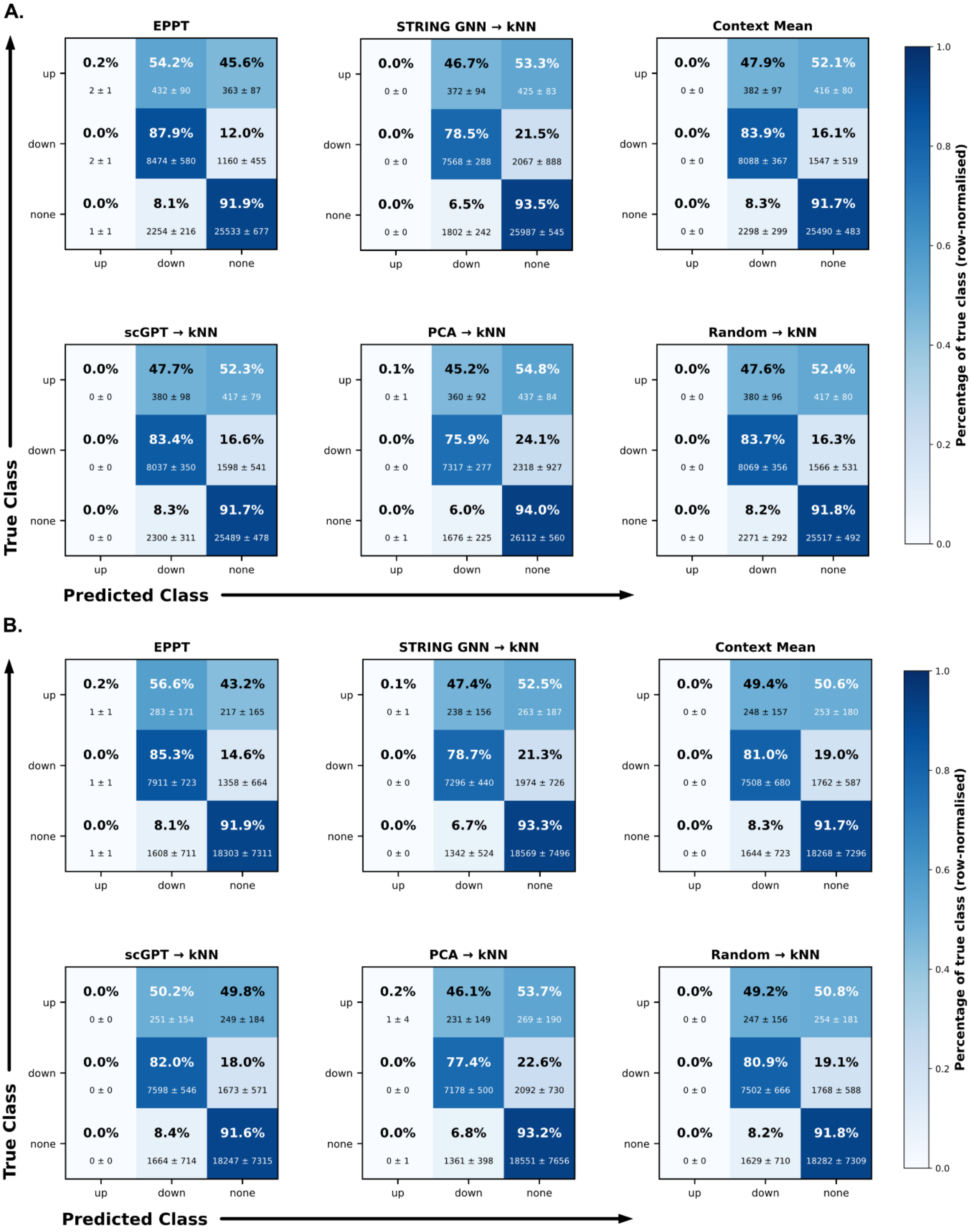


**Supplementary Figure 1. Differentially expressed gene (DEG) confusion matrix.** (**A**) Sci-Plex-3 training dataset. (**B**) D-SPIN training dataset. |LFC| >1 denotes differential expression. ‘up’ = positive DEG fraction, ‘down’ = negative DEG fraction, ‘none’ = unchanged gene fraction. Fraction classification is row normalized.

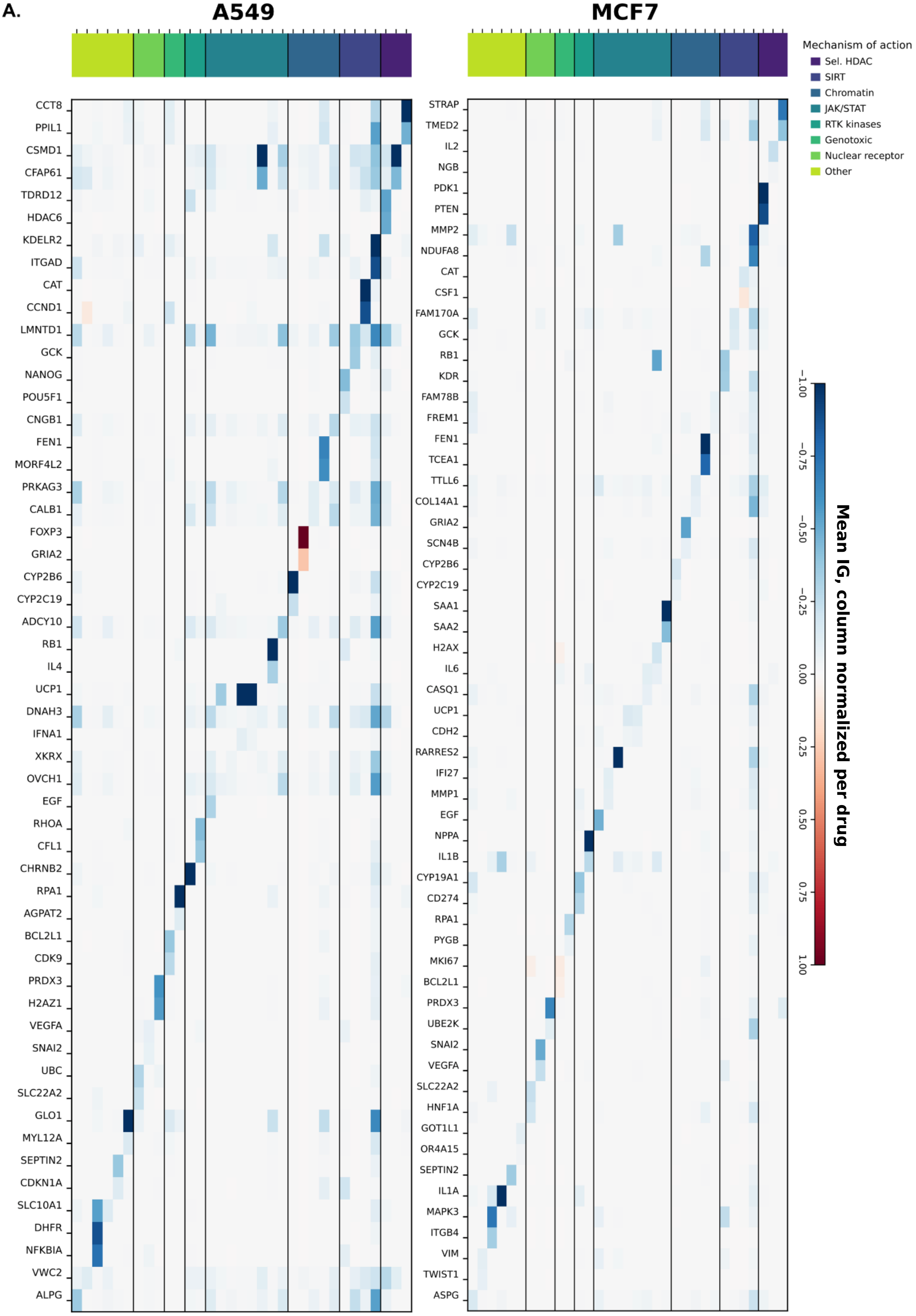


**Supplementary Figure 2. EPPT explainability module.** (**A**) Exemplar per drug top-n heatmap summarizing column normalized Integrated Gradient (IG) values per drug perturbation, grouped by method of action, stratified by cell-type label. Here top-n = 2. Ascribed dataset was Sci-Plex-3.

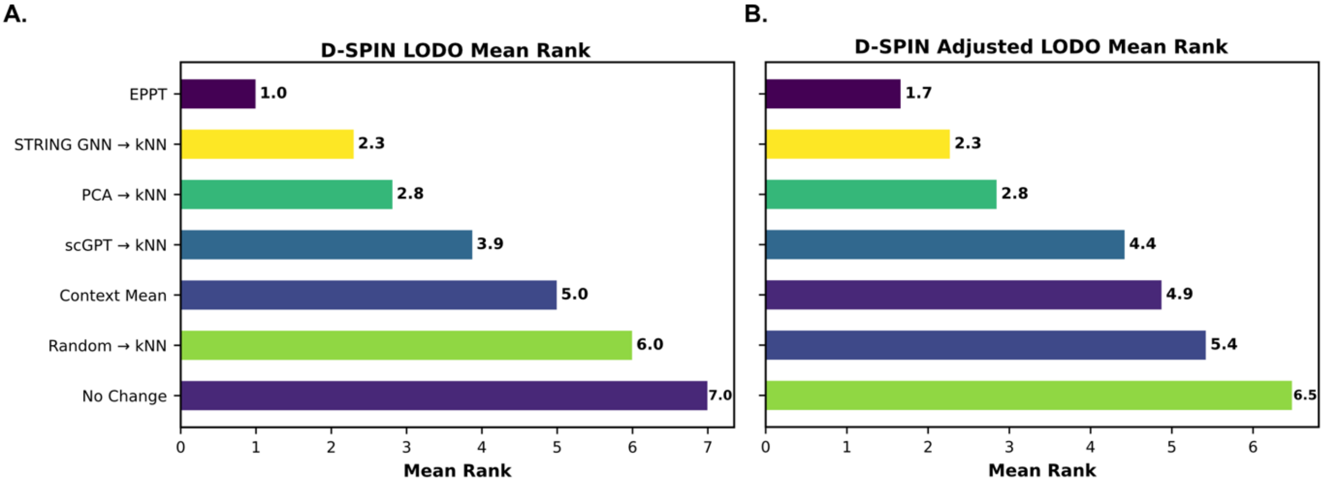



**Supplementary Figure 3.** (**A**) Method ranking by mean ranking of methods across all 33 LODO folds. 1 = best possible rank, 7 = lowest possible rank. (**B**) Control-adjusted method ranking across all 33 LODO folds when predicted LFC, and subsequent Huber loss is calculated with test sequestered control cells. n=33. Huber $\delta = 1$.

**Supplementary Table 1. Mean ± std pooled and sign-stratified model LFC predictive performance in differentially expressed genes (|LFC| >1) across all 33 folds of the D-SPIN training dataset.** N = 33. Prev is the AUPRC prevalence baseline. Underlined values indicate the best method result in class. *** denotes Holm corrected p<0.001, ** denotes Holm corrected p<0.01 versus all other baselines.

| Method | Huber (pooled) | Huber (+ve tail) | Huber (-ve tail) | AUPRC (pooled) | AUPRC (+ve tail) | AUPRC (-ve tail) |
| --- | --- | --- | --- | --- | --- | --- |
| EPPT | 1.07 ± 0.08* | 3.60 ± 0.37 | 0.59 ± 0.19*** | 0.92 ± 0.01*** | 0.64 ± 0.03*** | 0.92 ± 0.01** |
| No Change | 2.99 ± 0.07 | 1.44 ± 0.04*** | 3.28 ± 0.05 | 0.41 ± 0.04 | 0.10 ± 0.01 | 0.37 ± 0.05 |
| Context Mean | 1.94 ± 0.05 | 2.62 ± 0.14 | 1.80 ± 0.09 | 0.81 ± 0.01 | 0.43 ± 0.03 | 0.80 ± 0.01 |
| scGPT → kNN | 1.80 ± 0.06 | 2.72 ± 0.18 | 1.62 ± 0.11 | 0.85 ± 0.01 | 0.50 ± 0.03 | 0.84 ± 0.01 |
| PCA → kNN | 1.72 ± 0.11 | 2.58 ± 0.21 | 1.56 ± 0.12 | 0.89 ± 0.01 | 0.53 ± 0.04 | 0.89 ± 0.01 |
| STRING GNN → kNN | 1.70 ± 0.06 | 2.65 ± 0.22 | 1.52 ± 0.10 | 0.91 ± 0.01 | 0.60 ± 0.05 | 0.91 ± 0.01 |
| Random → kNN | 1.94 ± 0.05 | 2.63 ± 0.14 | 1.80 ± 0.09 | 0.81 ± 0.01 | 0.41 ± 0.02 | 0.79 ± 0.01 |
| | | | | *Prev: 0.41 ± 0.04* | *Prev: 0.10 ± 0.01* | *Prev: 0.37 ± 0.05* |

**Supplementary Table 2. Mean ± std pooled directional correlation-based model predictive performance in differentially expressed genes (|LFC| >1) across all 33 folds of the D-SPIN training dataset.** N = 33. Underlined values indicate the best method result in class. *** denotes Holm corrected p<0.001, ** denotes Holm corrected p<0.01 versus all other baselines.

| Method | Spearman rho (pooled) | Spearman rho (+ve tail) | Spearman rho (-ve tail) | Pearson R (pooled) | Pearson R (+ve tail) | Pearson R (-ve tail) |
| --- | --- | --- | --- | --- | --- | --- |
| EPPT | 0.22 ± 0.07*** | -0.45 ± 0.07*** | 0.19 ± 0.12*** | 0.31 ± 0.02 | -0.41 ± 0.11** | 0.53 ± 0.08*** |
| No Change | — | — | — | — | — | — |
| Context Mean | 0.08 ± 0.04 | -0.52 ± 0.05 | -0.01 ± 0.06 | 0.25 ± 0.03 | -0.48 ± 0.07 | 0.42 ± 0.04 |
| scGPT → kNN | 0.08 ± 0.04 | -0.53 ±0.04 | -0.03 ± 0.06 | 0.28 ± 0.02 | -0.47 ± 0.08 | 0.44 ± 0.05 |
| PCA → kNN | 0.07 ± 0.06 | -0.50 ± 0.06 | -0.09 ± 0.06 | 0.33 ± 0.04 | -0.45 ± 0.06 | 0.43 ± 0.05 |
| STRING GNN → kNN | 0.08 ± 0.07 | -0.53 ± 0.07 | -0.08 ± 0.07 | 0.33 ± 0.04 | -0.46 ± 0.09 | 0.46 ± 0.05 |
| Random → kNN | 0.08 ± 0.04 | -0.50 ± 0.05 | 0.01 ± 0.06 | 0.26 ± 0.03 | -0.46 ± 0.07 | 0.41 ± 0.04 |
